# Interpreting bulk neuroendocrine trajectories in prostate cancer: cell-state composition and the limits of sparse time courses

**DOI:** 10.64898/2026.12.18.775219

**Authors:** Adeola Raphael Adepoju, John Omoju, Islamiat Modupeoluwa Jimoh-Alabi, Emeka Eze Joshua Iweala

## Abstract

Neuroendocrine prostate cancer (NEPC) arises through lineage plasticity under androgen-targeted therapy, and its kinetics are usually inferred from bulk time courses with few timepoints. In order to determine what such data can and cannot show, and what single-cell data add, four public datasets were reanalysed: bulk RNA-seq from ten PARCB xenografts, a castration time course of the LTL331/LTL331R xenograft, and six human biopsies. All ten tumours crossed an operational neuroendocrine (NE) score threshold within eight weeks, but onset was bracketed only to within two to five weeks. Interval-censored analysis was compatible with exponential through moderately regular onset (Weibull shape 2.0, 95% CI 0.6–4.5). The regularity suggested by interpolated onset times (coefficient of variation 0.43) is therefore not evidence of regular timing, and in simulations interpolation-based intervals rejected exponential onset in 37% of exponential replicates. Only two tumours left the NE-high state, so residence times could not be estimated. In the single-cell data, mixture-model summaries suggested distinct mechanisms of bulk decline but disagreed with model-free statistics. After downsampling to a common depth, the decline in three tumours reflected a falling fraction of NE-score-positive cells, with no fall in the intensity of strongly positive cells, while a fourth tumour did not decline. In LTL331, luminal-low, NE-score-positive cells formed 3.8–4.1% of cells in the last castration-stage sample, as against 0.1% before castration, and the relapse-stage samples were mostly NE-score-positive. In the human biopsies, such cells ranged from absent to the majority. These findings indicate that bulk trajectories can conceal changes in cellular composition, that sparse sampling does not identify onset or residence-time distributions, and that mixture-model summaries should be checked against model-free, depth-matched comparisons before mechanisms are attributed.

**Author summary:** Neuroendocrine prostate cancer is an aggressive form of the disease that can develop when tumour cells stop depending on androgen signalling and change their identity. How fast, how regularly and how reversibly this change occurs is usually inferred from samples taken at only a few timepoints and measured in bulk, which averages over millions of cells. In this study, four public datasets were used to show why such inferences can be misleading. When tumours are sampled sparsely, the timing of the change is known only to within weeks, and a regular process cannot be distinguished from a random one. In the same vein, a popular clustering summary of single-cell data suggested cellular mechanisms that disappeared in simpler comparisons, which showed that falling bulk signals mostly reflected fewer cells expressing neuroendocrine genes. Meanwhile, in one tumour model, a small population of neuroendocrine-like, luminal-low cells appeared before the tumour as a whole had changed. Code and design recommendations for time-course studies of cell-state change are provided.

## Introduction

Neuroendocrine prostate cancer (NEPC) is an aggressive, androgen receptor (AR)-independent phenotype, and it has become increasingly common with the use of potent AR-signalling inhibitors [1–3]. It arises largely through lineage plasticity of adenocarcinoma cells. The contributing events include loss of *RB1*, *TP53* and *PTEN*, amplification of *MYCN* and *AURKA*, activity of factors such as FOXA2, SOX2 and ASCL1, and epithelial–mesenchymal transition and stemness programmes [4–8]. Whether NEPC arises mainly by reprogramming of treated adenocarcinoma cells or by expansion of rare, pre-existing plastic cells, however, remains a matter of debate [9].

These two possibilities imply different dynamics at the cellular level, and for this reason the kinetics of the transition have attracted much interest: when it starts, how regular its timing is, whether it can reverse, and whether the change of state retains a memory of its history. In Waddington’s landscape, cell states are attractors and transitions are barrier crossings [10,11]. Such systems are usually modelled with Fokker–Planck equations that assume memoryless fast variables [12]. Heavy-tailed waiting times, on the other hand, would give non-Markovian dynamics, for example of fractional order [13,14]. Testing these ideas requires data from the transition itself, but the longitudinal data available are bulk and single-cell time courses with only a handful of timepoints per tumour.

Two features of such data can be misleading. First, when events are observed only between samples, event times are interval-censored. Interpolation between samples assigns each event a precise time that the design does not support, and measures of regularity, and any inference about memory drawn from them, may then reflect the sampling schedule. Second, bulk scores average over cells, so a falling score may mean that fewer cells express a programme or that each cell expresses less of it. In addition, single-cell comparisons between samples can be distorted by sequencing depth and dropout, particularly when zero-inflated scores are summarised with mixture models.

In this study, four public datasets were reanalysed in order to establish what bulk time courses can show about the timing and stability of neuroendocrine (NE) states, and what single-cell data add. These were a patient-derived organoid model of forced NEPC transformation (PARCB; ten tumours with bulk and four with single-cell data) [15], the LTL331/LTL331R xenograft, in which NEPC emerges after castration [16–18], and six human castration-resistant biopsies [19]. Onset was first analysed as an interval-censored event. Single-cell samples were then compared with model-free statistics after the sequencing depth had been equalised, and both concerns were finally tested by simulation with known truth. Memory is treated as a hypothesis, and the data needed to test it are specified (S2 Text).

## Results

### Study design and units of replication

The three experimental systems used in this study play different evidential roles (S1 Table). In PARCB, ten tumours derived by transformation of basal epithelial cells [15] were profiled by bulk RNA-seq at four to six timepoints (weeks 0–18), and four of them (P2, P5, P6 and P7) were also profiled by single-cell RNA-seq; each tumour contributes one sample per timepoint. LTL331, on the other hand, is a single xenograft lineage sampled by single-cell RNA-seq before castration and 2, 4, 8, 12 and 16 weeks after host castration, together with two samples of the castration-relapsed sub-line LTL331R labelled 20 and 22 weeks. Ni *et al.* (2026) treat these two samples as a single relapse stage [18], so that comparisons with week 16 involve different samples and not consecutive observations of one tumour. The human data comprise one biopsy from each of six patients [19]. Samples and cells were scored with composite NE and luminal scores, and cells above an operational NE threshold are called NE-score-positive (Methods). Cell-level intervals describe sampling variation within one sample and not reproducibility across biological replicates.

### Sparse sampling does not identify the onset-time distribution

Operational onset was defined as the first crossing of an NE score of 2.0, a threshold chosen after inspecting the overall range of scores (Methods). All ten tumours crossed it within eight weeks of transformation (Fig 1). Onset, however, was observed only as a bracket between the last sample below and the first sample at or above the threshold (Fig 2A). For seven tumours the bracket ran from the week-0 baseline to the first post-transformation sample at four to five weeks, while for the other three it was two weeks wide (median width 4.0 weeks, range 2–5). Linear interpolation inside these brackets gave a mean onset of 3.9 weeks with a coefficient of variation (CV) of 0.43, which suggests regular timing. Interpolated values, however, are confined to their brackets by construction, and for the seven early tumours they cannot lie outside the first four to five weeks whatever the true timing.

**Fig 1.**
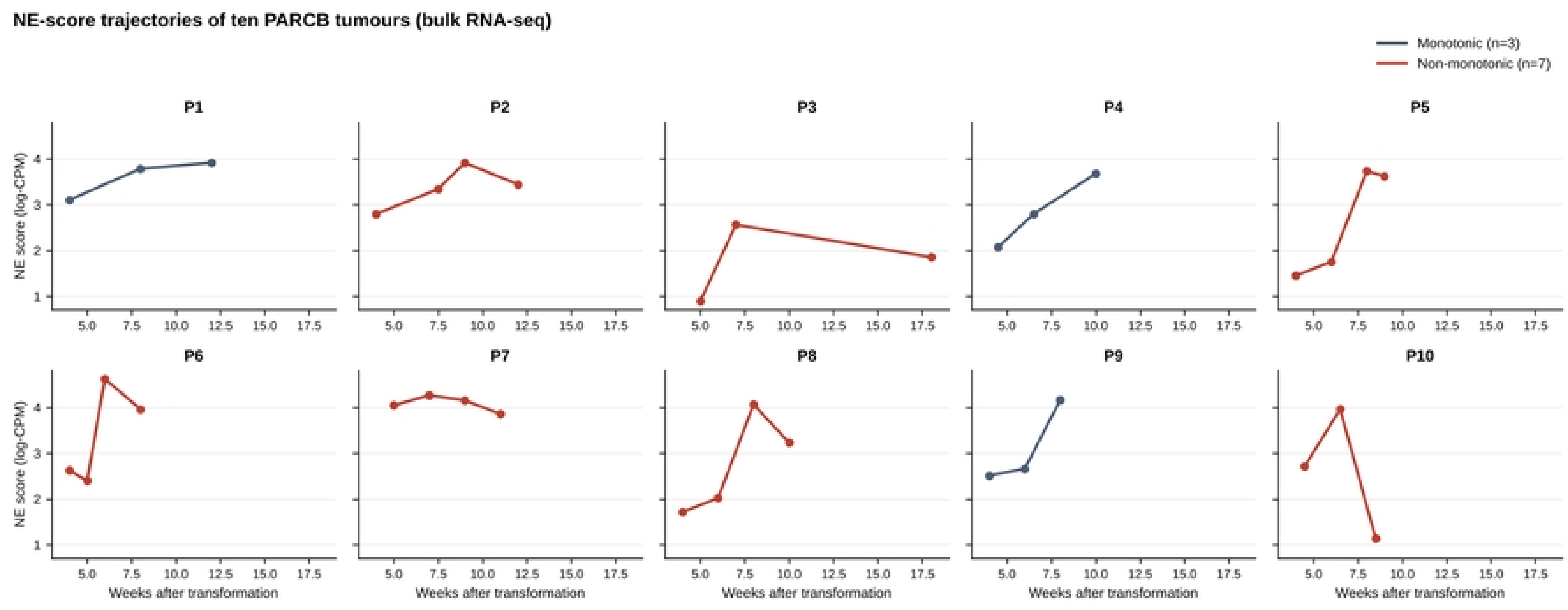
NE-score trajectories of ten PARCB tumours (bulk RNA-seq). Composite NE score at each post-transformation sample, by weeks after transformation. Navy, tumours monotonic across post-transformation samples (P1, P4, P9); red, tumours with at least one decrease between consecutive samples (non-monotonic).

**Fig 2.**
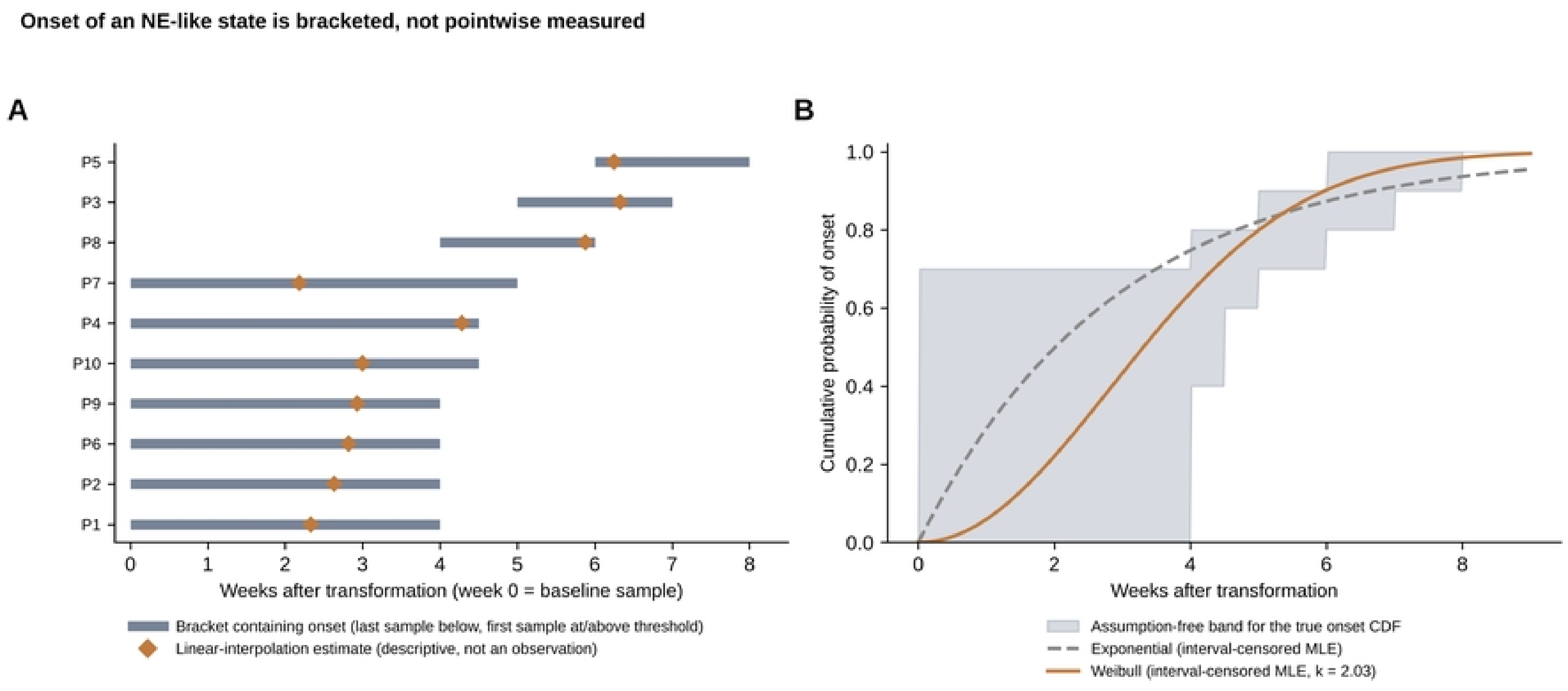
Onset of an NE-like state is bracketed rather than observed. (A) For each tumour, the bar spans the last sample below and the first sample at or above the NE-score threshold of 2.0; diamonds mark linear-interpolation estimates (anchored on the higher-scoring week-0 sample), which are descriptive and not observations. (B) Assumption-free band for the onset-time cumulative distribution implied by the brackets (lower bound, fraction of tumours whose bracket ends by time t; upper bound, fraction whose bracket begins before t), with interval-censored maximum-likelihood exponential and Weibull distributions overlaid; both lie within the band.

For this reason, interval-censored maximum likelihood was used, in which each tumour contributes the probability that onset fell inside its bracket. Onset times were compatible with an exponential (memoryless) distribution (mean 2.9 weeks) and also with a Weibull distribution of shape 2.03 (95% profile-likelihood CI 0.63–4.48; likelihood-ratio test against exponential, asymptotic p = 0.21, parametric-bootstrap p = 0.26; Fig 2B). Ten candidate distributions, including Erlang chains of two to six memoryless stages, could not be distinguished (ΔAICc 0.0– 3.5; Akaike weights 0.03–0.17; Table 1). Without any distributional assumption, the CV compatible with the brackets ranges from 0.14 to 1.71, which includes the exponential value of 1. Across thresholds from 1.0 to 3.5, the Weibull shape estimate was always above 1 (1.25– 2.24), but its confidence interval included 1 at 5 of 6 thresholds (S1 Fig). A five-gene score excluding *ASCL1* and *ASCL2* did depart from exponential (shape 3.65; asymptotic p = 0.004, bootstrap p ≤ 0.001 (resolution limit of 1,000 replicates)), whereas *ASCL1* and *ASCL2* alone did not. This survived Bonferroni correction for the ten related comparisons (S1 Fig) but, being post hoc, is regarded as hypothesis-generating.

**Table 1.** Interval-censored comparison of onset-time models (n = 10 tumours; operational onset threshold 2.0). AICc, small-sample-corrected Akaike information criterion; ΔAICc, difference from the best model; weights, Akaike weights. Erlang-k models are chains of k memoryless stages with equal rates; k was not penalised for post hoc selection.

| **Model** | **Free parameters** | **Log-likelihood** | **AICc** | **ΔAICc** | **Akaike weight** |
|---|---|---|---|---|---|
| Erlang-4 (4-stage Markov chain) | 1 | −8.42 | 19.35 | 0.00 | 0.17 |
| Erlang-5 (5-stage Markov chain) | 1 | −8.44 | 19.37 | 0.02 | 0.16 |
| Erlang-3 (3-stage Markov chain) | 1 | −8.47 | 19.44 | 0.09 | 0.16 |
| Erlang-6 (6-stage Markov chain) | 1 | −8.48 | 19.46 | 0.11 | 0.16 |
| Erlang-2 (2-stage Markov chain) | 1 | −8.63 | 19.75 | 0.41 | 0.14 |
| Exponential (one-stage Markov chain) | 1 | −9.10 | 20.69 | 1.34 | 0.09 |
| Weibull | 2 | −8.32 | 22.36 | 3.01 | 0.04 |
| Gamma | 2 | −8.42 | 22.56 | 3.21 | 0.03 |
| Log-normal | 2 | −8.52 | 22.76 | 3.42 | 0.03 |
| Delayed exponential | 2 | −8.56 | 22.83 | 3.48 | 0.03 |

### Post-onset trajectories and residence times

After onset, bulk NE scores were non-monotonic in seven of ten tumours (70%). This proportion fell to 60% and 40% when declines of at least 0.25 and 0.5 score units were required (S2 Fig). The most marginal case, P5 (decline 0.11 units), is not corroborated at single-cell level (below). Scores from the original study’s normalisation correlated closely with ours (r = 0.98; S5 Fig). Residence times were less informative. Only two tumours (P3 and P10) returned below the threshold, so residence in the NE-high state was right-censored in eight of ten tumours and its likelihood was degenerate; the Weibull shape diverged to the boundary of the parameter space, which reflects absent information and not a deterministic residence time. The prediction that dwell times in the acquired state are more heavy-tailed than onset times therefore cannot be tested. In the same vein, a nominal contrast in dispersion between interpolated onset times and post-onset durations was not identifiable: the two were negatively correlated (r = −0.74; S6 Fig), and the sign of the contrast was undetermined when onset varied within brackets (60% of draws at or below zero; median difference in CV −0.04, 95% interval −0.35 to 0.23; S3 Fig).

### Bulk declines in PARCB reflect fewer NE-score-positive cells once depth is controlled

Bulk data cannot show whether a falling score reflects fewer NE-expressing cells or lower expression per cell, so the single-cell data from four tumours were examined between TP5 and TP6, when the bulk NE score of each tumour fell. Gaussian mixture models of per-cell NE scores had at first suggested distinct mechanisms (S1 Text): a falling weight and mean of the high-NE component in P6, a falling weight with a rising mean in P2 and P5, and a rising weight in P7. These contrasts proved unreliable. The sample depths differed up to 5.5-fold (median UMIs per cell at TP5 and TP6: P5, 4,231 and 23,468; P2, 39,352 and 56,494; P6, 917 and 937; P7, 808 and 837; Fig 3A), up to 72% of cells had no detected NE gene, and the structure of the components changed between timepoints. In P7, for example, the low component at TP6 was a spike of zero scores holding 18% of cells, as against 73% of cells with a non-zero mean at TP5. Cells below a common depth were therefore discarded, the remainder was binomially downsampled to that common expected depth, and model-free statistics were compared (Methods; Table 2). In P6, P2 and P7, the pseudobulk NE signal fell, and so did the fraction of NE-score-positive cells at every cutoff examined (scores of 0.3, 0.6 and 1.0; at 0.6: P6, 19.5% to 4.9%; P2, 16.3% to 1.7%; P7, 26.0% to 20.4%; Fig 3B,C). In contrast however, the intensity of strongly positive cells did not fall. Among cells scoring at least 0.6, the mean score changed by −0.006 in P6, +0.106 in P2 and +0.007 in P7 (95% CIs all include zero), although the mean among cells at the lowest cutoff fell modestly in all three. P5 behaved differently, since neither signal fell: pseudobulk NE rose from 3.3 to 5.0 and the fraction of NE-score-positive cells from 1.1% to 6.4% at 0.6, so that the marginal bulk decline in P5 is not corroborated.

**Fig 3.**
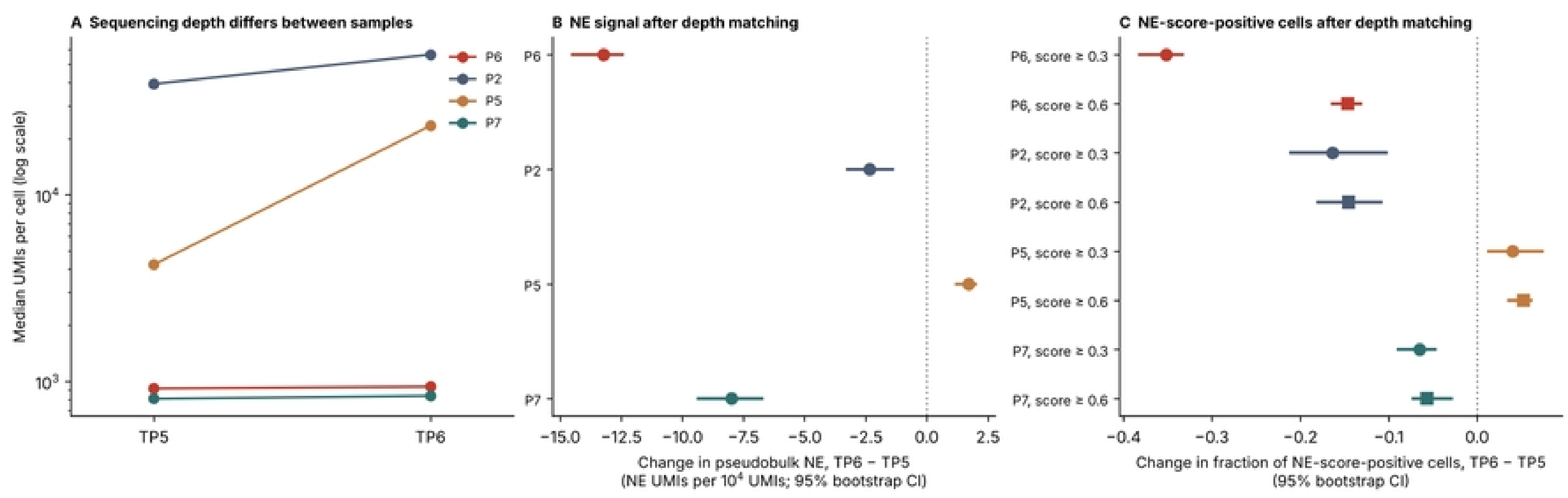
Depth-matched, model-free comparison of TP5 and TP6 in four PARCB tumours. (A) Median UMIs per cell at TP5 and TP6 (log scale). (B) Change in pseudobulk NE signal (TP6 minus TP5) after discarding cells below a common depth and binomially downsampling the remainder to that depth. (C) Change in the fraction of cells with NE score at or above 0.3 (circles) and 0.6 (squares). Intervals are 95% cell-level bootstrap percentile intervals; each tumour is one sample per timepoint, so intervals reflect sampling of cells within samples, not variation between tumours.

**Table 2.** Depth-matched, model-free comparison of TP5 and TP6 in four PARCB tumours. Changes are TP6 minus TP5 with 95% cell-level bootstrap intervals (500 resamples); results at other cutoffs and across ten downsampling draws are in S3 Data. d, common expected depth (UMIs per cell).

| **Tumour** | **Cells retained (TP5 / TP6)** | **d** | **Pseudobulk NE per 10<sup>4</sup> UMIs: TP5 → TP6; change [95% CI]** | **Cells with NE score ≥ 0.6: TP5 → TP6; change in percentage points [95% CI]** | **Mean NE score among cells ≥ 0.6: change [95% CI]** |
|---|---|---|---|---|---|
| P6 | 3,662 / 2,000 | 680 | 19.7 → 6.5; −13.2 [−14.5, −12.5] | 19.5% → 4.9%; −14.6 [−16.4, −13.2] | −0.006 [−0.049, +0.033] |
| P2 | 381 / 522 | 29,429 | 6.6 → 4.2; −2.3 [−3.2, −1.4] | 16.3% → 1.7%; −14.5 [−18.0, −10.9] | +0.106 [−0.036, +0.252] |
| P7 | 3,314 / 3,169 | 633 | 32.1 → 24.1; −8.0 [−9.3, −6.7] | 26.0% → 20.4%; −5.7 [−7.3, −2.9] | +0.007 [−0.011, +0.027] |
| P5 | 982 / 2,124 | 3,398 | 3.3 → 5.0; +1.7 [+1.2, +2.0] | 1.1% → 6.4%; +5.2 [+3.6, +6.1] | +0.110 [+0.057, +0.213] |

Collectively, these results show that the bulk declines in P6, P2 and P7 coincide with falling fractions of NE-score-positive cells, without a fall in the intensity of strongly positive cells. Such a pattern would be expected both when NE-score-positive cells are lost or diluted and when individual cells switch abruptly from positive to negative. Gradual relaxation of every cell would, in addition, shift the positive cells downwards, which was seen only at the lowest cutoff. Distributional data alone cannot separate these alternatives without lineage-resolved or repeated measurements.

### A luminal-low NE-score-positive subpopulation precedes the relapse-stage transition in LTL331

We then asked whether a comparable cellular change precedes a bulk transition in a second, mechanistically distinct model. Among 55,702 LTL331/LTL331R cells that passed quality control (S2 Table), NE-score-positive cells were defined against the pre-castration reference (score ≥ 0.32, the 99.9th percentile of week-0 cells). These cells were rare before castration (0.11%), did not exceed that rate at weeks 2, 4 and 8, and were slightly above it at week 12 (0.49%). They were clearly elevated at week 16 (4.1%; 164 of 3,985 cells) and formed the majority of the two relapse-stage samples (76% and 61%; Fig 4B). Results were similar with all deposited cells (week 16, 3.8%) or a stricter filter (3.9%; S2 Table). At week 16, the population-level NE score was still only 0.046, as against 0.58 in the first relapse-stage sample (Fig 4A), so that the bulk average understated the early cellular change.

**Fig 4.**
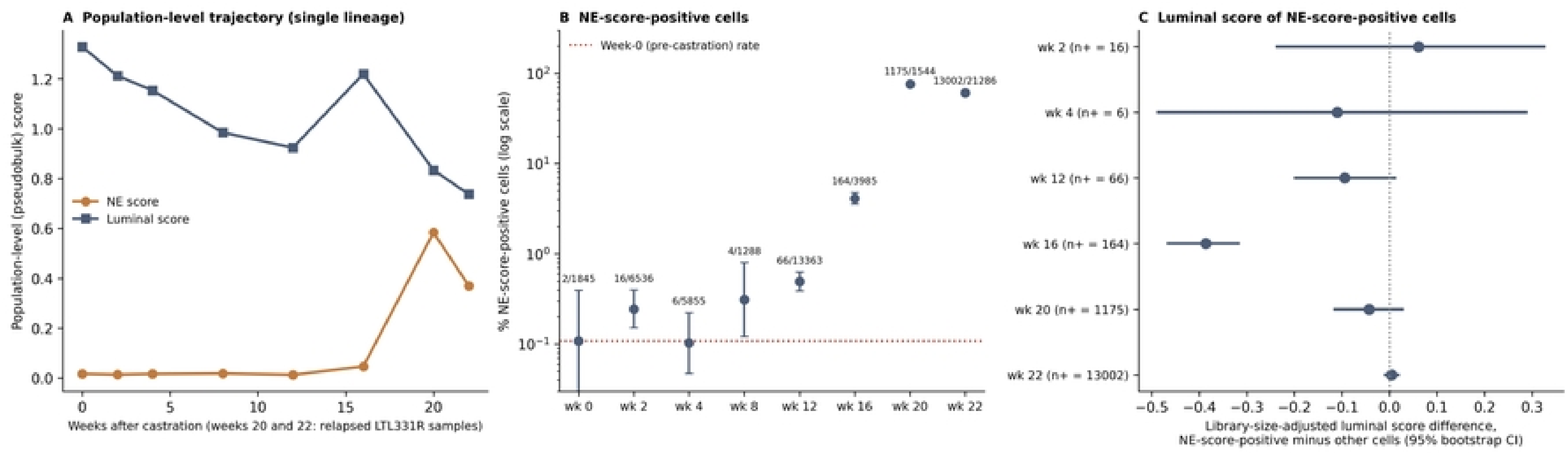
Model-free analysis of LTL331/LTL331R (single lineage; cells passing QC1). (A) Population-level (pseudobulk) NE and luminal scores by weeks after castration; weeks 20 and 22 are relapse-stage LTL331R samples. (B) Percentage of NE-score-positive cells (score at or above the 99.9th percentile of week-0 cells), with Wilson 95% intervals and cell counts; dotted line, week-0 rate. (C) Library-size-adjusted difference in luminal score between NE-score-positive and other cells (negative, luminal-low), with 95% bootstrap intervals, for weeks with at least five NE-score-positive cells. Intervals reflect sampling of cells within one lineage.

To find out whether these cells represent a coordinated identity switch, their luminal scores were compared with those of the other cells. At equal sequencing depth, the NE-score-positive cells of week 16 were luminal-low (library-size-adjusted difference in luminal score −0.39, 95% bootstrap CI −0.47 to −0.32; −0.28 in all cells and −0.35 with the stricter filter), with reductions in both the keratin (−0.27) and the AR (−0.62) scores (Fig 4C). The raw differences at weeks 2 and 4 looked similar but disappeared after adjustment, which shows that they reflected depth and not a luminal-low phenotype. Likewise, in the relapse-stage samples the NE-score-positive cells were not luminal-low (adjusted differences −0.043 and +0.005), because the lower AR (−0.41 at week 20) was offset by retained or higher keratin scores (+0.14). This agrees with the retention of KRT8 and KRT18 in terminal NEPC reported by Ni *et al.* (2026) [18]. The limits of this evidence are clear: the cells come from one serially passaged lineage, so cell-level intervals and tests are descriptive; the relapse-stage samples derive from a different sub-line, so week-16 cells are not shown to be precursors of the later population; and NE-score positivity is operational.

### NE-score-positive cells in human biopsies range from absent to the majority

Finally, six cross-sectional biopsies [19] were used to ask whether NE-score-positive cells also occur in unmanipulated human tumours. Cells with a score ≥ 0.3 were rare in P1 (6 of 3,961 cells) and P3 (3 of 1,517), uncommon in P4 (0.9%) and P5 (0.4%), moderately frequent in P6 (9.3%) and the large majority in P2 (94.7%; S4 Fig). Where they were numerous, they were not luminal-low at equal depth. The library-size-adjusted difference in luminal score was +0.30 (95% CI +0.25 to +0.34) in P6 and +0.46 (95% CI +0.31 to +0.59) in P2 at a cutoff of 0.3, and close to zero in P2 at 0.6 (+0.05; −0.02 to +0.10). P4 (15 cells) and P5 (37 cells) were too small for interpretation. The NE-score-positive cells in these tumours are therefore better described as hybrid cells that retain luminal marker expression than as a distinct NE-high, luminal-low population. A bootstrap likelihood-ratio test for bimodality had flagged P2, P4, P5 and P6, but such tests reject a single Gaussian for any zero-inflated score and are not used as evidence of distinct states (S1 Text).

### Simulations with known truth show what these designs can identify

Since the foregoing analyses rest on specific designs, their conclusions were tested against known truth. Onset times for ten tumours were simulated from exponential, Weibull k = 2 and k = 4 distributions with a common mean of 3.5 weeks and were sampled on the PARCB schedule or weekly (Methods; Fig 5A,B; S5 Data). On the PARCB schedule, interpolated CVs were compressed under exponential truth (median 0.81 against a true value of 1). The bootstrap interval for the CV covered the true value in only 63% of replicates, and an interval excluding 1 occurred in 37% of exponential replicates (nominal 5%). The asymptotic interval-censored test, on the other hand, gave 10% false positives under exponential truth. With a bootstrap-calibrated critical value (5% by construction), its power was 17% for k = 2 and 27% for k = 4, rising to 67% and 100% with weekly sampling, and the 95% profile interval for the shape covered the true value in 90–97% of replicates. A CV as low as the observed 0.43 was uncommon under exponential truth (below 0.5 in 3% of replicates), so that the data lean towards moderately regular onset, but only under the simulated score model.

**Fig 5.**
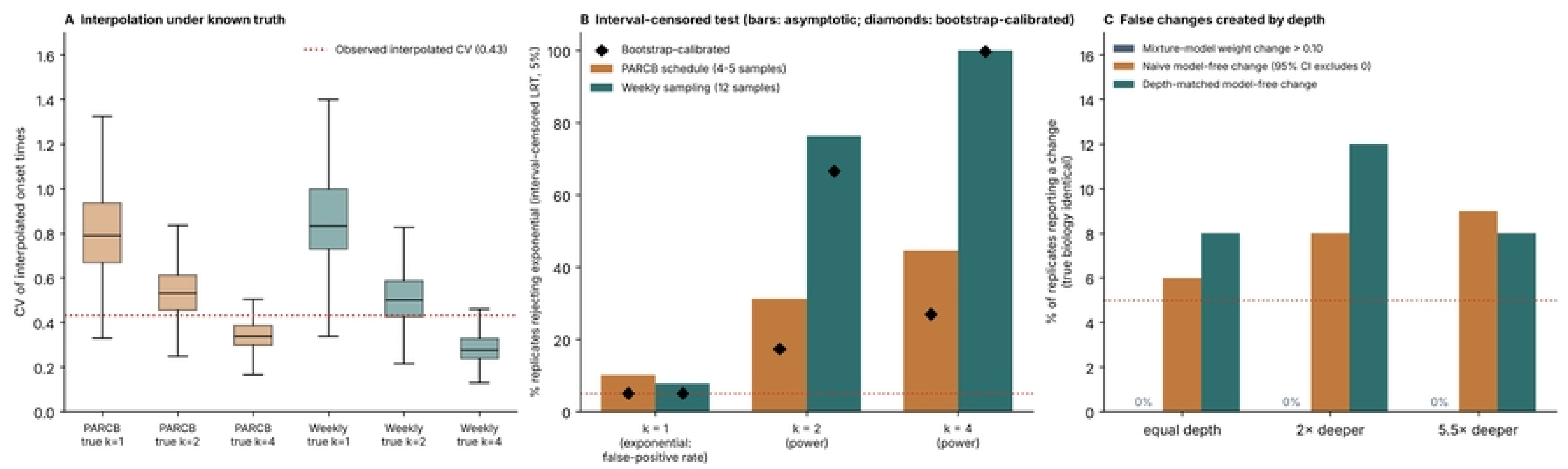
Simulations with known truth. (A) CV of interpolated onset times under exponential (true CV 1), Weibull k = 2 (0.52) and k = 4 (0.28) onset on the PARCB schedule (orange) or weekly sampling (teal); dotted line, observed CV (0.43). (B) Percentage of replicates in which the interval-censored likelihood-ratio test rejected exponential onset (n = 10 tumours); dotted line, 5%. (C) Percentage of replicates reporting a change between two samples with identical biology at equal, 2-fold and 5.5-fold different depth, for mixture-model weights, naive model-free comparison and depth-matched comparison; dotted line, 5%.

We asked whether sequencing depth alone can generate spurious single-cell contrasts. Pairs of samples with identical biology (25% NE-high cells) were simulated at equal, 2-fold and 5.5-fold different depth (Fig 5C). In this simple two-class model, the mixture-model weight did not change spuriously in any replicate. The naive and depth-matched model-free comparisons had false-positive rates somewhat above the nominal 5%, with a standard error of about 2–3 points per scenario (naive 6%, 8% and 9%; depth-matched 8%, 12% and 8%). A true decline from 25% to 10% NE-high cells, in addition, was detected by all three methods at a 5.5-fold depth difference. Depth alone therefore does not explain the discordance between mixture weights and model-free statistics in the real data (for example in P5). It must arise from features absent from the simulation, such as continuous variation in expression and structured dropout.

## Discussion

The results of this investigation demonstrate that conclusions about the timing and mechanism of NE-state change depend heavily on the sampling design and on sequencing depth. Onset times were bracketed to two to five weeks and were compatible with exponential through moderately regular distributions. The falling bulk NE scores in three PARCB tumours coincided with falling fractions of NE-score-positive cells. In LTL331, a luminal-low, NE-score-positive subpopulation was detectable in the last castration-stage sample, before the relapse-stage samples became mostly NE-score-positive.

The central statistical lesson is that interpolation overstates certainty. The interpolated onset times gave a CV of 0.43, a value conventionally read as clock-like. Yet seven of the ten brackets began at baseline and ended at the first post-transformation sample, so that interpolated values could not lie outside the first four to five weeks whatever the true timing. In simulations on this schedule, interpolation-based intervals excluded the exponential value in 37% of exponential replicates. Interval-censored likelihood is better calibrated but, on this schedule, its power is limited (17% and 27% for Weibull shapes of 2 and 4). The data therefore neither establish nor exclude regular onset, whereas weekly sampling would give 67% and 100%. Furthermore, the hint of regularity in a score without ASCL1 and ASCL2 persisted after bootstrap calibration and Bonferroni correction but, being post hoc, needs testing with denser sampling. Future studies should accordingly sample at intervals short relative to the expected timescale, include more than one early sample, and analyse onset and residence times with interval-censored models.

Single-cell data are essential for the interpretation of bulk trajectories, but the PARCB analysis shows that they are only as informative as the comparison allows. The mixture-model weights suggested relaxation in one tumour, selective loss in two and expansion in a fourth. These weights, however, did not track the NE-score-positive fraction; in P5, for example, the high-component weight fell while the NE signal rose. Matching the depth removed these distinctions, but the simulations show that depth alone does not generate such discordance (S5 Data). It more probably reflects zero inflation and continuous variation that two-component fits do not capture. What remained was simpler: where the bulk signal fell, the fraction of NE-score-positive cells fell, and the strongly positive cells did not weaken. This pattern cannot distinguish loss or dilution of NE-score-positive cells from their abrupt reversion, and a fraction-based reading depends on arbitrary score cutoffs, although the conclusions were stable across three.

The LTL331 data add a cellular perspective on the bulk transition. A rare, luminal-low NE-score-positive subpopulation was detectable in the last castration-stage sample, when the bulk NE score was still low. This is consistent with the report of the study that ASCL1-positive NEPC cells appear at 12 and 16 weeks [18]. In the same vein, the NE-score-positive relapse-stage samples lacked luminal suppression because AR fell while the keratins were retained. The bulk scores therefore understated the early cellular change. The observation, however, comes from one lineage, from timepoints that do not follow individual cells, and from relapse-stage samples of a different sub-line. It shows that this behaviour can occur but not how often, and it does not show that the week-16 cells give rise to the later population. The human biopsies, on the other hand, likewise contained NE-score-positive cells that were not luminal-low. This cautions against treating the NE and luminal programmes as mutually exclusive in clinical samples, although these data are cross-sectional.

The present findings bear on, but do not test, the question of whether post-onset dynamics are non-Markovian. Onset timing is compatible with memoryless and multi-stage Markov descriptions, a non-exponential first-passage time would not by itself imply memory in a hidden fast variable (S2 Text), and residence times cannot be identified with two exits. Fractional-order equations [13] remain one candidate among semi-Markov and multi-state models [14]. Adjudicating among them would require interval-censored likelihood comparison of residence-time models in time courses sampled densely relative to exit times, followed long enough to observe many exits, in many independent lineages and at controlled sequencing depth. No fractional order was therefore fitted.

Limitations of this study include the following. First, the PARCB single-cell data cover four tumours at one pair of timepoints each, and the thresholds for onset and positivity are operational and were set after the score ranges had been inspected. Second, our quality filters for LTL331 differ from those of the data owners, who retained fewer cells [18], although the conclusions held across filters. Third, NE-like transcriptional states, in addition, are not equivalent to histologically defined NEPC, and the simulations use simple generative models that show what these designs can detect, not how real tumours behave.

In conclusion, bulk neuroendocrine trajectories can conceal changes in cellular composition, and sparse sampling together with variable sequencing depth can create or hide apparent kinetic structure. Interval-censored event models, depth-matched model-free single-cell comparisons and an explicit separation of cells from biological replicates are practical safeguards in time-course studies of cell-state change.

## Materials and methods

### Datasets

Public data were retrieved from the Gene Expression Omnibus (GEO; RRID:SCR_005012). These were the PARCB bulk (GSE240057) and single-cell (GSE240056) counts [15], the LTL331/LTL331R single-cell matrices (GSE297328) [17,18] and the counts of six human biopsies (GSE137829) [19] (S1 Table). The LTL331 samples are labelled pre-castration and 2, 4, 8, 12, 16, 20 and 22 weeks, the last two being relapse-stage LTL331R samples.

### Scores and operational thresholds

Counts were normalised per sample (bulk: counts per million; single-cell: UMIs per 10,000 UMIs) and log1p-transformed. The NE score is the mean over *SYP, CHGA, NCAM1, ASCL1, ASCL2, INSM1* and *NEUROD1* (*NEUROD1* was omitted for the human biopsies because it was not consistently detected), and the luminal score is the mean over *KRT8, KRT18* and AR (keratin score, *KRT8* and *KRT18*; AR score, AR). The bulk onset threshold of 2.0 was chosen after the range of scores (0.20–4.62; midpoint 2.41) had been inspected, as a round value in the lower half.

### Onset, residence and dispersion analyses

Onset in each tumour was taken as the bracket (L, R] defined by the last sample below and the first sample at or above the threshold (all baseline samples were below it); a tumour that never crossed was right-censored. Exponential, Weibull, gamma, log-normal, delayed-exponential and Erlang (two to six stages) distributions were fitted by interval-censored maximum likelihood, maximising Σ log[S(L) − S(R)], and were compared by AICc and Akaike weights. Exponential versus Weibull was tested by likelihood ratio (asymptotic, one degree of freedom, and by a parametric bootstrap under the fitted exponential null and the actual sampling times of each tumour). The Weibull shape interval was obtained by profile likelihood, and assumption-free CV bounds by optimisation over onset times within brackets. Interpolated estimates were computed for description only. A trajectory was called non-monotonic if any decrease occurred between consecutive post-transformation samples. Residence time was the time from onset to the first return below the threshold (interval- or right-censored). The dispersion contrast was examined by drawing onset times uniformly within their brackets (100,000 draws).

### Depth-matched single-cell comparison (PARCB)

In the PARCB single-cell data, cells with a library size below d, the 20th percentile of the pooled library sizes of the two samples, were discarded. Each UMI of the remaining cells was retained independently with probability d divided by the library size (binomial thinning), so that the retained counts followed Binomial(count, d/N) and the realised library sizes varied around the common expected depth d. The thinned NE counts plus a binomial draw for the remaining UMIs gave the realised library size used for normalisation. Pseudobulk NE (NE UMIs per 10,000 UMIs), the fraction of cells with an NE score of at least 0.3, 0.6 and 1.0, and the mean score among such cells were then computed. Intervals are cell-level bootstrap percentile intervals (500 resamples within each sample), and ten independent thinning draws were used to assess stability.

### LTL331/LTL331R and human biopsy analyses

For LTL331/LTL331R, the library size, number of genes detected and mitochondrial UMIs of each cell were extracted. The primary analyses used cells with at least 200 genes and at most 20% mitochondrial UMIs (QC1), and all cells and a stricter filter (at least 500 genes, at most 10%; QC2) served as sensitivity analyses. Cells were called NE-score-positive when their NE score was at or above the 99.9th percentile of the week-0 cells of the same cell set. Frequencies are given with Wilson intervals and were compared with week 0 by a one-sided Fisher test, which is descriptive only. The differences in luminal, keratin and AR scores between NE-score-positive and other cells were estimated by ordinary least squares on positivity and log library size, with cell-level bootstrap intervals (300 resamples), and by a library-size-decile-stratified difference (S2 Table). For each human biopsy, NE-score-positive cells (score ≥ 0.3 or 0.6) were compared with the other cells by the same regression (at least ten cells per group).

### Simulation study

Onset times for ten tumours were drawn from exponential and Weibull (shape 2 and 4) distributions with a mean of 3.5 weeks. The scores followed a logistic rise (baseline 0.3, plateau 4.2, slope 1 week) that crossed 2.0 at the true onset, with Gaussian noise (SD 0.25), and were sampled on the PARCB schedule or weekly (1,000 replicates per condition). Each replicate was analysed by interpolation (bootstrap interval for the CV, 200 resamples) and by the interval-censored likelihood-ratio test. For the depth experiments, pairs of 1,000-cell samples were drawn from a two-class model (25% NE-high cells; Poisson counts; log-normal depths; parameters in S1 Text) with identical biology or a decline to 10% NE-high cells, and were analysed by two-component mixtures and by naive and depth-matched model-free comparisons (100 replicates; 100 bootstrap resamples).

### Statistical considerations and software

The experimental unit is the tumour (PARCB, human biopsies) or the lineage (LTL331). The cell-level intervals and p values quantify sampling variation within a sample and are not evidence of reproducibility across biological replicates. Mixture-model analyses (S1 Text) are retained for transparency only. All analyses were done in Python (RRID:SCR_008394) 3.12.3 using pandas (RRID:SCR_018214), NumPy (RRID:SCR_008633), SciPy (RRID:SCR_008058), scikit-learn (RRID:SCR_002577) and Matplotlib (RRID:SCR_008624), with seeded random number generators.

## Data and code availability

All datasets analysed are public: GEO GSE240057 and GSE240056 (PARCB; SuperSeries GSE240058), GSE297328 (LTL331/LTL331R) and GSE137829 (human biopsies). All derived results are provided as S1–S5 Data (files S1_Data.json to S5_Data.json) and all analysis code as S1–S6 Code (files S1_Code.py to S6_Code.py, released under the MIT licence), and S1 Table lists sample identities. The LTL331/LTL331R data were obtained from the data owners before public release and are now publicly available. The complete reproducibility archive, including the analysis code and supporting files, is available on GitHub and archived on Zenodo (https://doi.org/10.5281/zenodo.25291294).

## Acknowledgments

We thank the investigators who generated and publicly released the datasets analyzed in this study. We are particularly grateful to the authors of the LTL331/LTL331R study for providing access to the single-cell data before their public release, which made the longitudinal reanalysis presented here possible.

## Supporting information

**S1 Text.** Extended methods and superseded analyses. Full methods for every analysis, the superseded mixture-model analysis, per-sample sequencing depth, and details of the bootstrap and simulation procedures.

**S2 Text.** Theoretical note: adiabatic elimination, memory and what would constitute evidence for fractional dynamics.

**S1 Table.** Dataset and sample manifest. Accessions, samples, labels and cell numbers for all datasets analysed.

**S2 Table.** LTL331/LTL331R: sensitivity to quality filtering and library-size adjustment. Frequencies of NE-score-positive cells and library-size-adjusted luminal, keratin and AR score differences under three cell sets.

**S1 Fig. Sensitivity of the interval-censored onset analysis.** (A) Weibull shape (points) with 95% profile-likelihood intervals across NE-score thresholds (dotted line, k = 1, exponential). (B) The same for four marker sets, each at the midpoint of its own range; ASCL1 alone and ASCL2 alone include tumours that never reached the threshold (right-censored). P values are parametric-bootstrap p values for the likelihood-ratio test against exponential, uncorrected for multiple comparisons.

**S2 Fig. Sensitivity of the non-monotonic trajectory rate to the minimum decline required for classification.** The dotted line marks the decline in the most marginal case (P5).

**S3 Fig. The sign of the contrast in dispersion between post-onset duration and onset time is not identified.** Distribution of CV(post-onset duration) minus CV(onset time) when each tumour’s onset time is drawn uniformly within its bracket (100,000 draws); amber, value from interpolated estimates; dotted, zero.

**S4 Fig. Model-free, depth-adjusted analysis of NE-score-positive cells in six cross-sectional biopsies.** (A) Percentage of cells with an NE score at or above 0.3 or 0.6 (labels give cell numbers; zero values are plotted at the axis floor). (B) Library-size-adjusted luminal score difference between NE-score-positive and other cells with 95% bootstrap intervals, for tumours with at least ten NE-score-positive cells; negative values indicate luminal-low NE-score-positive cells.

**S5 Fig. Cross-check of the composite NE score against the original study’s normalisation.** Composite NE score from our reprocessing against the original study’s log2 upper-quartile-normalised values across 55 bulk samples (r = 0.98).

**S6 Fig. Onset time and post-onset duration are negatively correlated.** Onset time (interpolation estimate with its bracket) against time from onset to the observed peak across ten tumours (Pearson r = −0.74), the dependency expected when duration is computed as peak time minus onset time within a fixed observation window.

**S1 Code.** Mixture-model fitting and bootstrap test (Python).

**S2 Code.** Onset brackets, interval-censored models, parametric bootstrap, sensitivity analyses and bulk checks (Python).

**S3 Code.** Model-free analysis of LTL331/LTL331R (Python and awk).

**S4 Code.** Depth-matched comparison of PARCB timepoints (Python and awk).

**S5 Code.** Model-free analysis of the human biopsies (Python).

**S6 Code.** Simulation study with known truth (Python).

**S1 Data.** Results of the onset analysis (JSON).

**S2 Data.** Results of the LTL331/LTL331R analysis (JSON).

**S3 Data.** Results of the depth-matched PARCB comparison (JSON).

**S4 Data.** Results of the human biopsy analysis (JSON).

**S5 Data.** Results of the simulation study (JSON).

## Notes

### Competing Interest Statement

The authors have declared no competing interest.

